# Aging Hallmarks links transcriptomic aging with blood biomarkers and population disease patterns

**DOI:** 10.64898/2026.12.02.770964

**Authors:** Fei Wu, David Furman

## Abstract

Molecular aging measures are rarely available at population scale, whereas clinical blood tests are widely available. Using paired blood RNA-sequencing and laboratory data from the Health and Retirement Study, we developed models estimating fourteen transcriptomic Aging Hallmarks scores from fourteen clinical blood measurements. Laboratory estimates correlated with RNA-derived scores at a mean Pearson R=0.583. Among approximately one million adults in Oracle Health Real-World Data, the overall acceleration index was positively associated with all eight recorded disease groups and fourteen of fifteen ICD-10 chapters. For the eight disease groups, odds ratios per standard deviation ranged from 1.05 to 1.54, with the strongest association for heart disease. Across 96 matched score–disease associations, between-cohort log odds ratios correlated at 0.767, and 90.6% agreed in direction. Paired molecular–laboratory cohorts can therefore serve as population anchors, extending RNA-based aging scores to settings where only routine blood tests are available.

## Introduction

Aging involves many interacting cellular and molecular processes, and people of the same chronological age differ substantially in health and physiological function. The hallmarks framework provides a biological rationale for studying these processes alongside global measures of aging.^1^ Linking these dimensions to population health requires measures that work across molecular studies, community cohorts and clinical settings.

Blood gene-expression studies have identified age-related transcriptional patterns and examined the clinical correlates of transcriptomic age.^2^ Conserved transcriptomic patterns of aging and mortality have also informed module-specific clocks across mammalian tissues and species.^3^ Complementary proteomic studies have related organ-associated and putative cell-associated aging signatures to disease.^4,5^ All of these approaches depend on molecular assays. Routine clinical blood tests, by contrast, are available in populations where such assays are not, and could be used to estimate molecularly informed scores at far larger scale.

A cohort with omics, blood laboratory measurements and health outcomes in the same participants can serve as a **population anchor**. Within such a cohort, models linking laboratory values to molecular scores can be built and tested; because the laboratory tests are shared, those models can then be applied to other populations. The Health and Retirement Study (HRS) provides this opportunity through its 2016 venous blood study and RNA-sequencing subsample.^6,7^ In this setting, blood-test models estimate RNA-derived aging scores, allowing their clinical associations to be examined at a scale extending beyond the molecularly characterized cohort.

Clinical PhenoAge provides a related perspective on aging measurement. It combines chronological age with nine laboratory biomarkers and was developed using mortality information; its associations with morbidity and mortality were subsequently evaluated in independent population data.^8,9^ Aging Hallmarks instead uses clinical blood measurements to estimate transcriptomic targets. Comparing the two approaches helps separate what a measure is trained on from the outcomes it is later associated with.

We used paired RNA and laboratory measurements in HRS to develop laboratory estimates of Aging Hallmarks scores and evaluate their agreement with RNA-derived targets in held-out participants. We applied the models to an independent clinical population, examined associations with eight disease groups and fifteen chapters of the World Health Organization (WHO) International Classification of Diseases, Tenth Revision (ICD-10), and compared disease-association patterns shared with HRS. A separately defined clinical PhenoAge cohort provided additional context.

## Results

### Study populations and blood measurements

The HRS RNA cohort included 3,744 participants aged 56–100 years. Laboratory quality control retained 3,717 participants, including 778 in the held-out test sample (Table 1; Figure 1). Of the laboratory participants, 3,628 had all fourteen selected measurements, 88 lacked one and one lacked two.

**Figure 1.**
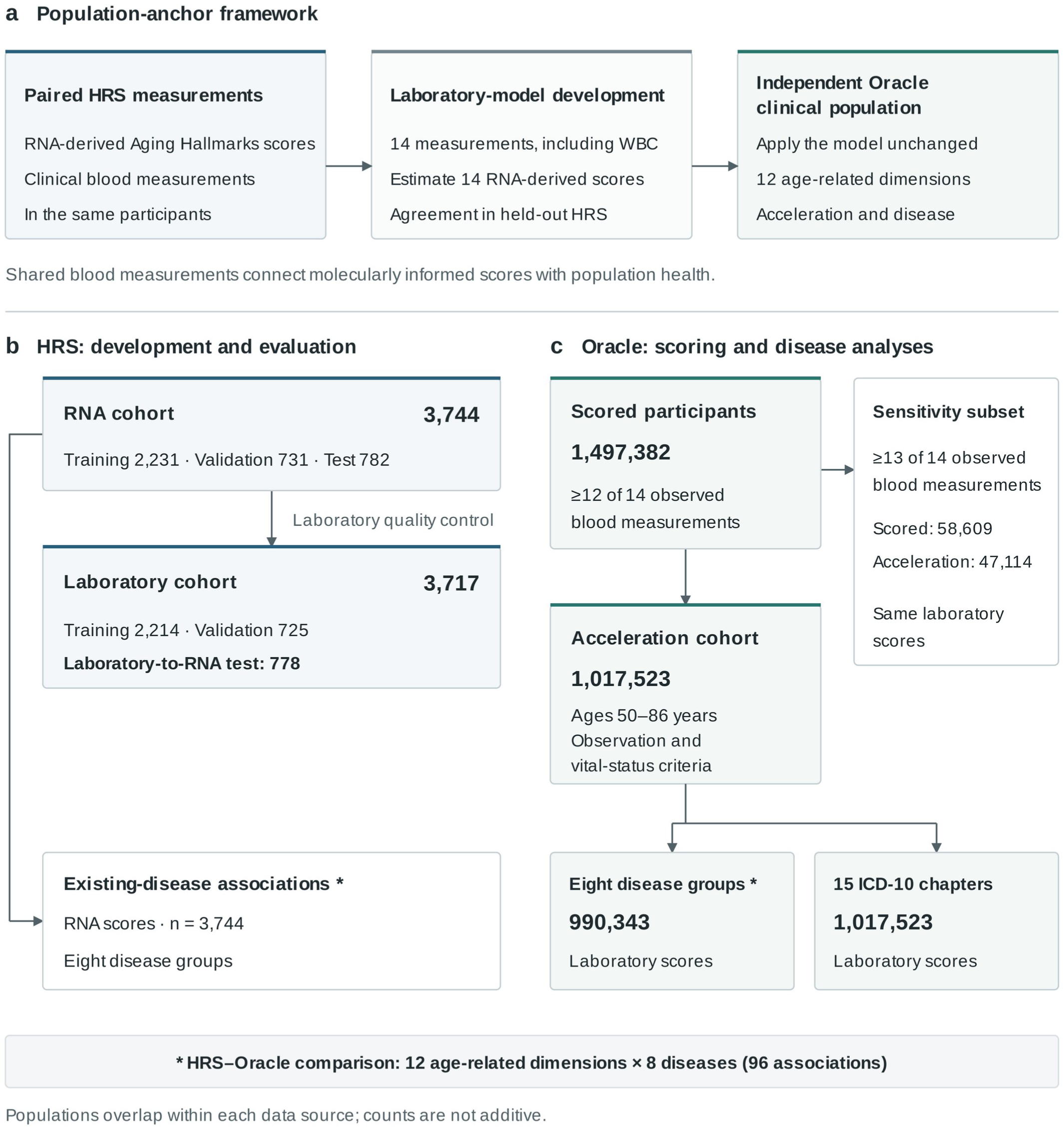
Population-anchor framework and study populations. (a) Paired RNA and blood measurements in the Health and Retirement Study (HRS) connect molecularly informed Aging Hallmarks scores with an independent Oracle clinical population. The laboratory model uses fourteen blood measurements, including white blood cell count (WBC), to estimate fourteen RNA-derived scores: twelve age-related dimensions and the separately defined immune-health and metabolic-health scores. Laboratory-to-RNA agreement is evaluated in held-out HRS participants; the model is applied unchanged to Oracle. Oracle acceleration and disease analyses use the twelve age-related dimensions. (b) Laboratory-model evaluation and RNA-score associations with previously diagnosed conditions branch separately from the HRS RNA cohort. (c) Oracle participants with at least twelve of fourteen originally observed, valid blood measurements form the scored population. The sensitivity subset with at least thirteen observed measurements uses the same laboratory scores. The acceleration cohort branches into analyses of eight disease groups and fifteen International Classification of Diseases, Tenth Revision (ICD-10) chapters. The eight-disease analysis additionally requires male/female recorded coding and at least 365 prior observable days. Asterisks identify the HRS RNA-score and Oracle laboratory-score disease associations compared across twelve dimensions and eight diseases (96 matched associations). Populations overlap within each data source; counts are not additive.

**Table 1.** Participant characteristics in HRS and the clinical chapter-analysis population.

| **Characteristic** | **HRS RNA cohort** | **Clinical chapter cohort** |
|---|---|---|
| Participants, n | 3,744 | 1,017,523 |
| Age range, years | 56–100 | 50–86 |
| Female, n (%) | 2,163 (57.77) | 558,048 (54.84) |
| Male, n (%) | 1,581 (42.23) | 459,407 (45.15) |
| Sex/gender unavailable, n (%) | 0 (0.00) | 68 (0.01) |
| White race, n (%) | 2,817 (75.24) | 850,039 (83.54) |
| Black race, n (%) | 622 (16.61) | 74,544 (7.33) |
| Race unavailable, n (%) | 9 (0.24) | 54,433 (5.35) |

HRS sex and clinical recorded gender are source-specific variables. Race rows show selected categories and missingness; categories were not harmonized. HRS additionally classified 296 participants as Other. Clinical categories additionally included Asian (30,441), American Indian or Alaska Native (5,741), and Native Hawaiian or Other Pacific Islander (2,325). Percentages use each column's total. The clinical mean age was 68.18 years. Counts for the HRS laboratory test sample and the eight-disease population are shown in Figure 1.

Clinical scoring included 1,497,382 participants with at least twelve of fourteen valid observed measurements in the year preceding 1 March 2023. Before imputation, 297 had fourteen measurements, 58,312 had thirteen and 1,438,773 had twelve. Most participants therefore had two measurements imputed. Eligibility for age-adjusted analyses yielded 1,017,523 participants aged 50–86 years, including 47,114 with at least thirteen observed measurements. Requiring male/female recorded coding and sufficient prior observation for the eight-disease comparison yielded 990,343 participants; the fifteen-chapter analysis used all 1,017,523 participants, so the two analysis populations overlap.

### Laboratory estimates of RNA-derived Aging Hallmarks

Across the twelve RNA age models, eight of which used expanded gene sets, the average held-out mean absolute error (MAE) in predicting chronological age was 6.239 years and the mean Pearson R was 0.568, compared with 6.561 years and 0.504 for models fitted using the original gene sets. All eight models incorporating additional mapped transcriptomic-module genes improved; the four retaining their original gene sets were unchanged (Supplementary Figure S7). Immune-health and metabolic-health scores retained their separate definitions and scales and were also estimated by the laboratory models. Chronological-age correlations for all fourteen RNA-derived scores are shown in Figure 2b.

**Figure 2.**
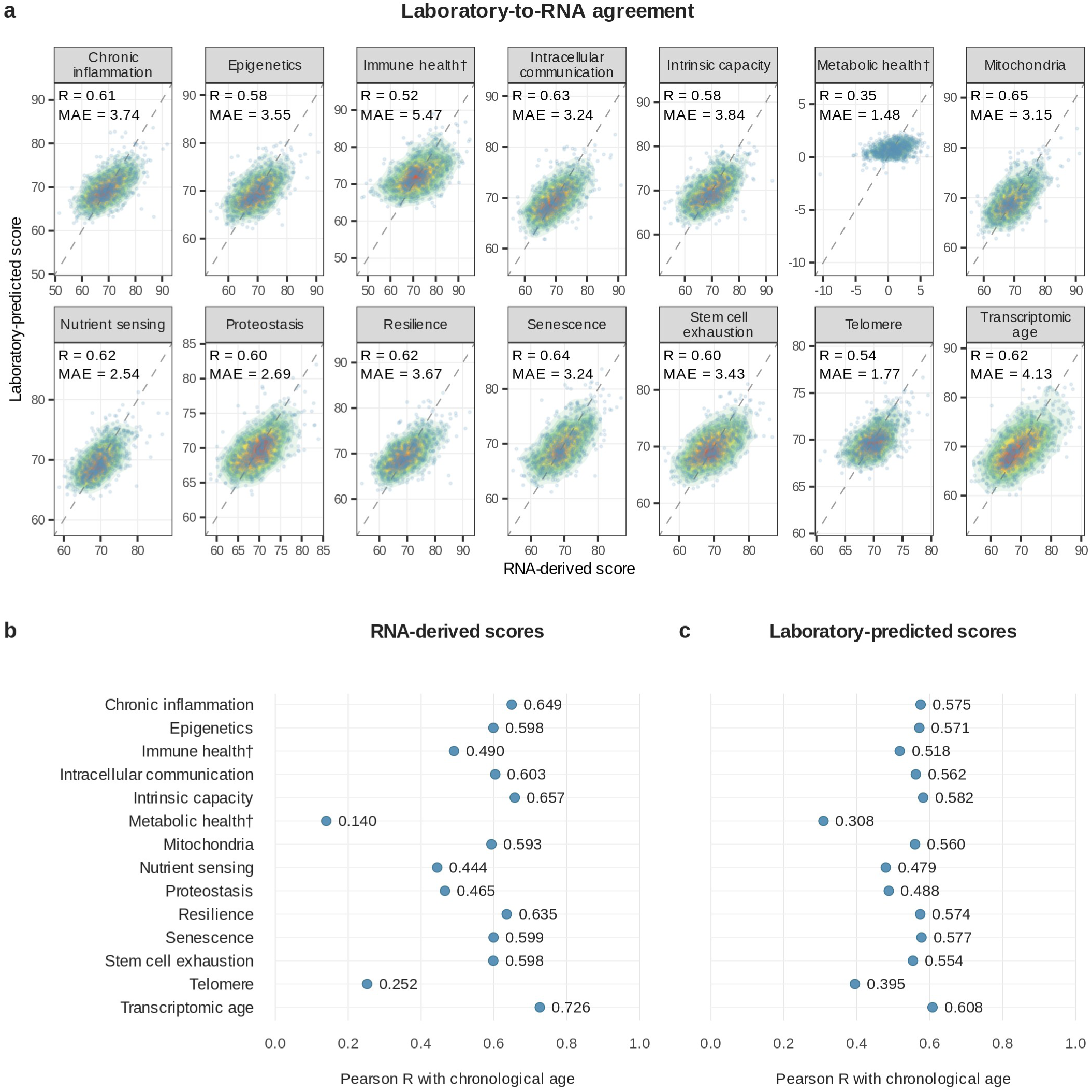
Laboratory-to-RNA agreement and chronological-age associations. (a) Agreement between RNA-derived Aging Hallmarks scores (horizontal axis) and laboratory predictions (vertical axis) in 778 held-out Health and Retirement Study (HRS) participants retained after laboratory quality control. The laboratory model uses fourteen blood measurements, including white blood cell count. Fourteen facets are arranged in two rows of seven; points represent participants, filled contours show their density and dashed lines indicate equality, with matched axis limits within facets. Annotations report Pearson R and mean absolute error (MAE). MAE is expressed in years on the twelve RNA age models’ predicted-age scales and in the separate native units of immune health and metabolic health (†). (b) Pearson correlations between chronological age and RNA-derived scores in 782 held-out HRS participants. Eight age-related models used expanded gene sets; four retained their original gene sets. (c) Chronological-age correlations for laboratory predictions in the same 778 participants as panel a. Panels b and c share score labels and correlation scales and show R only. All panels preserve the original score orientations, including intrinsic capacity and resilience, for which higher predicted age indicates older age rather than better function. Laboratory predictions used fixed coefficients and training preprocessing, with transformed-training-median imputation. Supplementary Table S1 and Data 12a–b provide laboratory metrics; Supplementary Figure S6 shows the complete laboratory-score chronological-age scatterplots.

The fourteen-measurement laboratory panel, which included white blood cell count (WBC), achieved a mean held-out Pearson R of 0.583 against the fourteen RNA-derived scores in 778 participants (Figure 2a). Correlations ranged from 0.350 for metabolic health to 0.646 for mitochondria. For the twelve age-scale scores, MAE ranged from 1.77 to 4.13 years on the RNA models’ predicted-age scales; immune-health and metabolic-health MAEs were 5.47 and 1.48 in their respective units (Supplementary Table S1). These errors quantify agreement with molecular-model outputs. Laboratory-predicted scores were also positively correlated with chronological age (R=0.308–0.608; Figure 2c). Complete chronological-age scatterplots are shown in Supplementary Figure S6.

For the fourteen-measurement panel, the mean validation MAE ratio relative to the full 49-measurement laboratory panel was 1.0464, and the largest target-specific ratio was 1.0787. Both met the panel-selection criteria. The corresponding mean test ratio was 1.0586, modestly exceeding the 5% mean tolerance used during validation. The reduced panel therefore retained part of the RNA-score information available from the larger laboratory set, with appreciable variation across targets. Laboratory measurement specifications and target-specific results are provided in Supplementary Table S1.

### Clinical acceleration scores and imputation performance

The clinical acceleration index had tenth- and ninetieth-percentile cutoffs of −1.061 and 1.212. The lower, middle and upper groups included 101,753, 814,017 and 101,753 participants, respectively. Its correlation with age was −0.001. Applying the same thresholds after descriptive recalibration in the subset with at least thirteen observed measurements yielded groups of 8,397, 31,017 and 7,700 participants, with an index–age correlation of −0.031.

Imputation accuracy was evaluated using artificially hidden measurements. For N-terminal pro-B-type natriuretic peptide (NT-proBNP), MAE was 0.988 standardized units with target-specific donors and 1.092 with complete-panel donors. The paired difference was −0.104 (95% participant-bootstrap interval −0.159 to −0.048; 458 participants). Cystatin C and total cholesterol comparisons were inconclusive, with 63 and 39 paired participants; each remaining target had fewer than twenty paired participants.

For the fourteen laboratory scores evaluated in 120 masked panels from sixty complete-panel participants, MAE intervals for eight scores favored target-specific imputation; the remaining comparisons were inconclusive (Supplementary Figure S1). Because the fourteen scores were calculated from the same masked laboratory panels, their error comparisons were not independent.

### Associations with eight disease groups

The overall acceleration index was positively associated with all eight recorded disease groups in 990,343 participants (Figure 3a). Odds ratios (ORs) per standard deviation (SD) within the eligible cohort ranged from 1.045 (95% CI 1.041–1.050) for arthritis to 1.544 (1.536–1.551) for heart disease. Associations were also observed for lung disease (1.429, 1.422–1.436), cancer (1.252, 1.246–1.258), hypertension (1.220, 1.214–1.226), stroke or transient ischemic attack (1.154, 1.144–1.163), diabetes (1.147, 1.142–1.152) and psychiatric disease (1.108, 1.104–1.113).

**Figure 3.**
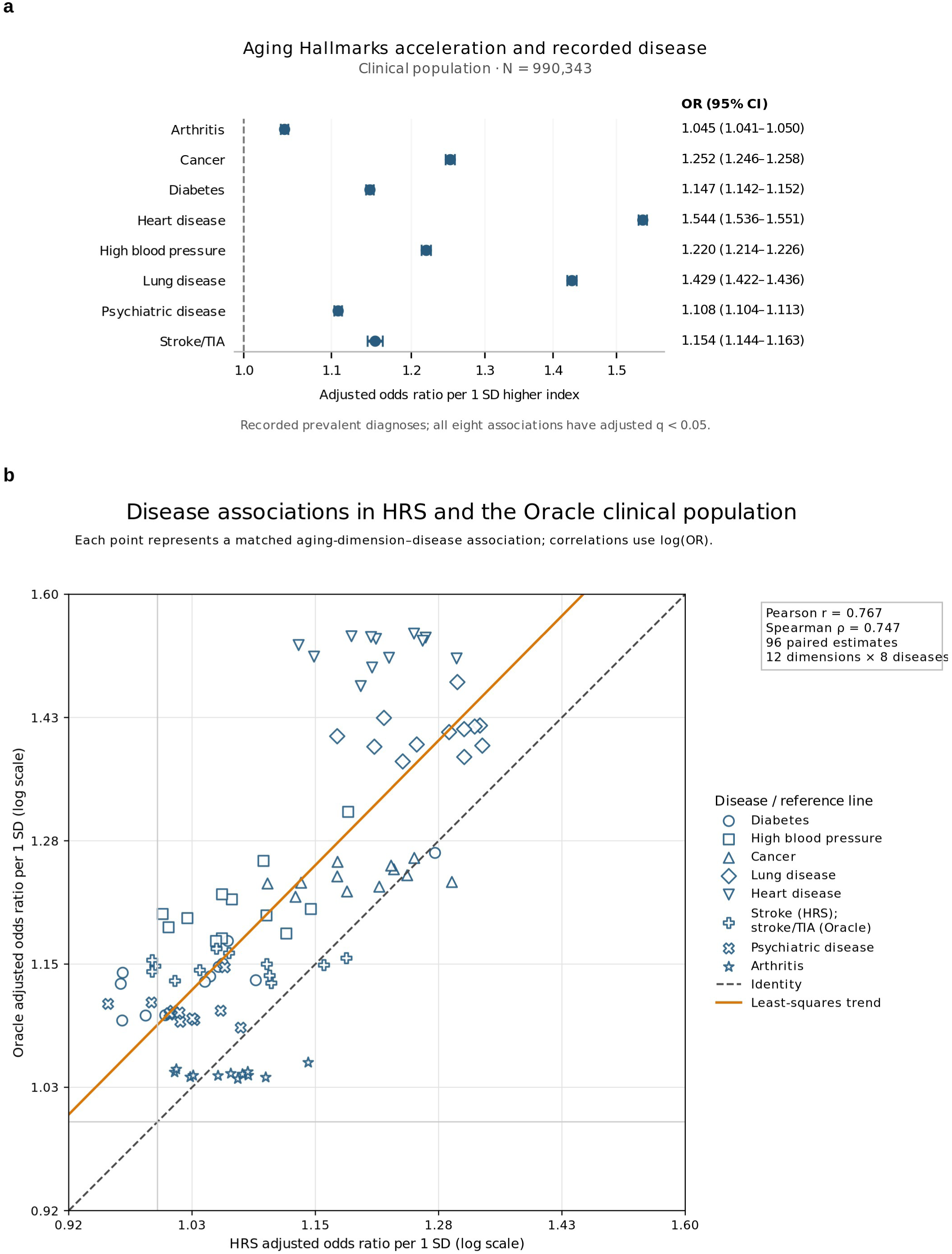
Eight disease groups and agreement of HRS and clinical associations. (a) ORs and 95% confidence intervals per eligible-cohort SD of the acceleration index in 990,343 participants. Models adjusted for age, recorded sex/gender, race, ethnicity, prior observation years, observed laboratory count and measurement recency. These eight index estimates belong to the 104-test primary BH family. Stroke/TIA includes transient ischemic attack. (b) Twelve pillars across eight diseases, comparing RNA-derived HRS scores and self-reported diagnoses in 3,744 participants with laboratory-derived scores and clinical diagnoses in 990,343. HRS models adjusted for age and sex; clinical models used the additional covariates above. Axes show ORs on logarithmic scales, and correlations use log ORs: Pearson r=0.767 and Spearman ρ=0.747, with 87/96 agreeing directions. Lines are descriptive. HRS stroke excludes the clinical definition’s TIA extension. Cohort-specific standardization and ascertainment differ. Supplementary Figures S2–S3 and Supplementary Data 1–2 and 5 provide complete associations.

All primary associations across the twelve pillars and overall index met the false-discovery criterion (q<0.05; Supplementary Figure S2). Overall-index associations remained positive when diagnoses were required on separate dates and when narrower disease definitions were used. For example, heart-disease ORs were 1.540 (1.533–1.548) with repeated diagnoses and 1.717 (1.708–1.725) under the narrower definition. Full primary estimates, case counts and diagnosis-definition sensitivities appear in Supplementary Table S2 and Supplementary Data 1–2.

### Agreement of disease associations between HRS and the clinical cohort

Across 96 matched pillar–disease associations, HRS and clinical-cohort log ORs had Pearson correlation 0.767 and Spearman correlation 0.747; 87 directions agreed (90.6%; Figure 3b).

The nine direction differences involved four diabetes, three stroke and two psychiatric-disease associations. All 48 shared HRS associations meeting its descriptive false-discovery criterion also met the clinical cohort’s primary criterion; the other 48 met the clinical criterion only.

This agreement held even though the cohorts differed in both exposure and outcome: HRS used RNA-derived scores and self-reported disease, whereas the clinical cohort used laboratory-derived scores and coded diagnoses. Supplementary Figure S3 and Supplementary Data 5 provide all matched associations.

### Associations across fifteen ICD-10 chapters

Among 1,017,523 participants, 168 of 180 primary pillar–chapter associations were positive and twelve were inverse; all inverse associations concerned ear and mastoid disease (Figure 4a). All met the primary false-discovery criterion, although nineteen ORs lay between 0.95 and 1.05. Examples per reference pillar SD included telomere with circulatory disease (OR 1.482, 95% CI 1.472–1.491), intracellular communication with blood/immune disorders (1.548, 1.541–1.555), and chronic inflammation with blood/immune disorders (1.556, 1.549–1.563).

**Figure 4.**
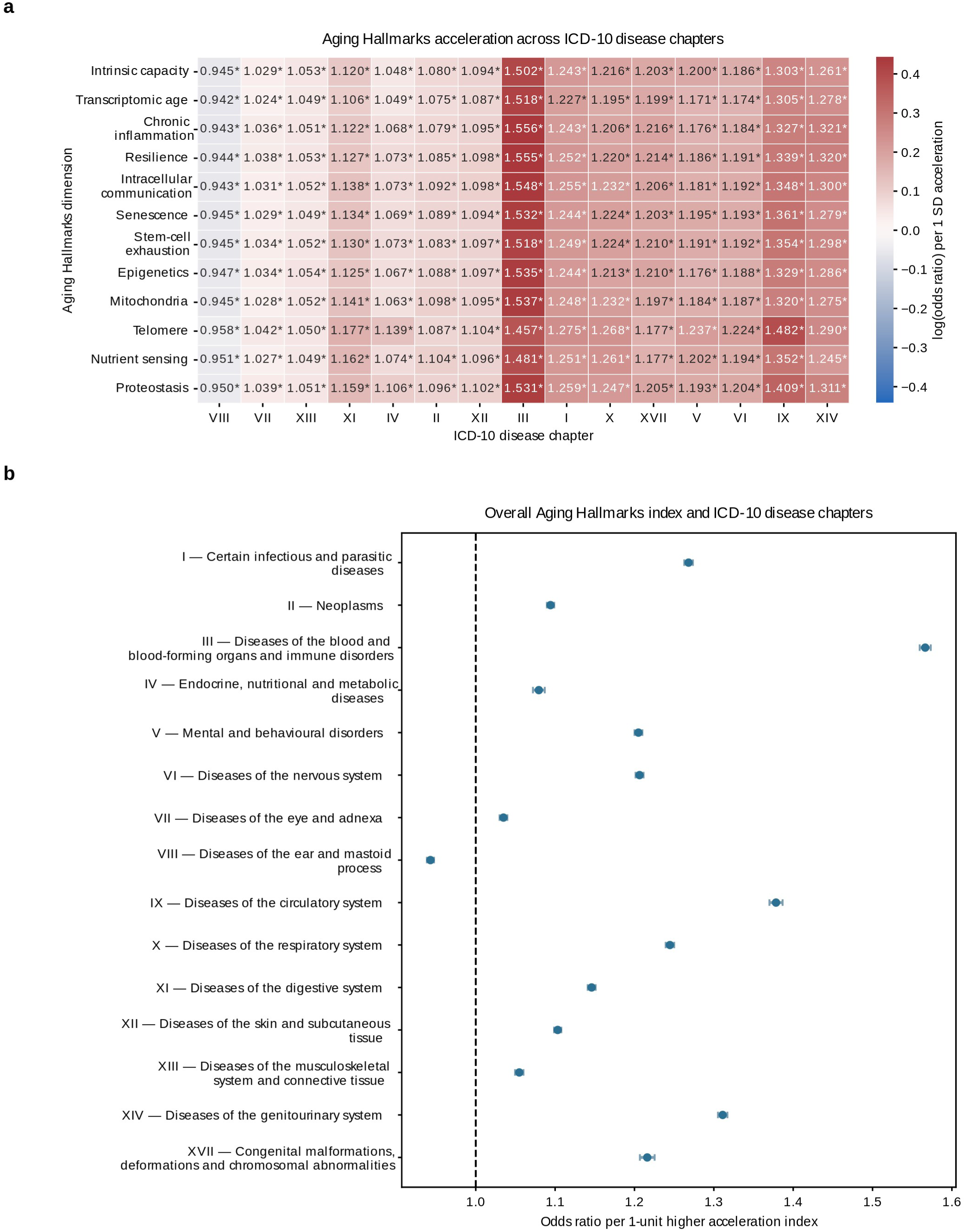
Aging Hallmarks associations across fifteen ICD-10 chapters. Associations in 1,017,523 participants with at least twelve observed laboratory measurements. (a) Twelve pillars across chapters I–XIV and XVII. Cell labels show ORs per reference pillar SD; color represents log OR. All 180 associations met the primary BH criterion, and the twelve inverse associations concern ear and mastoid disease. (b) Overall-index ORs and 95% confidence intervals per one-unit increase in the mean standardized residual index. Models adjusted for age, age squared, prior observation years and recorded gender. No additional FDR adjustment was applied to index estimates. Chapter key: I, infectious/parasitic; II, neoplasms; III, blood/immune; IV, endocrine/metabolic; V, mental/behavioural; VI, nervous system; VII, eye; VIII, ear/mastoid; IX, circulatory; X, respiratory; XI, digestive; XII, skin; XIII, musculoskeletal/connective tissue; XIV, genitourinary; XVII, congenital conditions. Full names, the ≥2-chapter endpoint and sensitivities appear in Supplementary Table S3 and Supplementary Data 3–4.

The overall index was positively associated with fourteen chapters and inversely associated with ear and mastoid disease (Figure 4b). At least two chapters were recorded in 976,274 participants (95.95%). For this broad burden endpoint, the OR was 1.233 (95% CI 1.219– 1.247) per one-unit increase in the index, attenuating to 1.131 (1.117–1.145) after adjustment for healthcare visits.

Pillar associations retained their directions in the repeated-diagnosis, alternative diagnosis-mapping and sensitivity analyses restricted to participants with at least thirteen observed measurements. Corresponding log-OR correlations with the primary analysis were 0.961, 0.999 and 0.868. The index–burden association remained positive with each sensitivity definition and with additional race/ethnicity adjustment. Supplementary Table S3 and Supplementary Data 3–4 provide all fifteen chapter estimates and sensitivities.

### HRS prevalent-disease associations

Six of seven selected HRS pillar–disease pairs met the positive-direction and within-family false-discovery criterion, and three met this criterion in the held-out participant sensitivity. Examples in the full cohort included chronic inflammation with lung disease (OR 1.31, 95% CI 1.19–1.45) and heart disease (1.27, 1.18–1.37), mitochondria with heart disease (1.21, 1.12 –1.30), and senescence with cancer (1.23, 1.13–1.35). Nutrient sensing with diabetes did not meet the criterion (0.97, 0.90–1.04). Full estimates are provided in Supplementary Data 7.

### Clinical PhenoAge and recorded disease burden

PhenoAge was available for 3,450,123 participants in a separately defined clinical population; 2,774,491 met morbidity-analysis eligibility. Scoring populations comprised 398,541 complete cases, 125,555 participants with imputed albumin or lymphocyte percentage, and 2,926,027 with imputed CRP. Their respective mean (SD) PhenoAge values were 64.44 (26.80), 61.70 (25.48) and 56.77 (23.56) years (Supplementary Table S4).

PhenoAge acceleration was positively associated with at least two recorded chapters in all three groups. ORs per five acceleration years were 1.170 (95% CI 1.160–1.180), 1.267 (1.246 –1.287) and 1.087 (1.084–1.090), respectively. Associations remained positive with repeated-diagnosis definitions and visit adjustment. Chapter-specific results and sensitivities are presented in Supplementary Figure S4 and Supplementary Data 6.

## Discussion

Paired transcriptomic and blood laboratory data in HRS enabled us to estimate RNA-derived Aging Hallmarks scores from clinical blood tests and examine their disease associations in approximately one million adults. The scores were associated with eight disease groups and fifteen ICD-10 chapters in the clinical population, with similar patterns and largely consistent directions of association across the eight disease groups assessed in both cohorts. These findings support the use of paired cohorts as population anchors, extending molecularly informed aging research to larger clinical populations where blood measurements are available but transcriptomic data are not.

In held-out HRS participants, laboratory estimates from the fourteen-measurement panel correlated with RNA-derived Aging Hallmarks scores (mean Pearson R=0.583), showing that routine blood tests capture a meaningful share of the signal in these RNA-based measures. Because the panel spans immune-cell, renal, hepatic and cardiometabolic measurements, the estimates integrate information across several physiological systems, in keeping with the multisystem nature of aging.

The two clinical analyses are complementary. The eight-group analysis links clinical associations directly to outcomes measured in HRS, whereas the chapter analysis shows that associations extend across a wider range of recorded conditions. Higher index values were associated with all eight disease groups and fourteen of fifteen chapters, indicating that the scores track disease across many organ systems rather than a single condition. These patterns were robust to alternative diagnosis definitions.

Clinical PhenoAge, constructed using mortality-related physiological variation, was also associated with recorded disease burden.^8,9^ This convergence indicates that routine blood measurements carry substantial information on disease burden; Aging Hallmarks complements mortality-trained measures by linking this information to RNA-derived targets informed by the hallmarks of aging.

Aging Hallmarks builds on cross-modality approaches in aging research. GrimAge used DNA methylation surrogates of measured proteins and smoking exposure within a mortality-related score.^10^ Aging Hallmarks instead learns relationships from routine clinical laboratory measurements to RNA-derived targets, making molecularly informed scores available wherever standard blood tests are collected. Large molecular resources, including UK Biobank proteomics linked to clinical biomarkers and health data, provide opportunities to evaluate similar designs across more populations and molecular measurements.^11^ Additional paired cohorts could broaden demographic representation, test compatibility across assays and assess whether laboratory estimates track within-person molecular change.

Our study has several limitations. Aging Hallmarks scores are defined by the gene sets and models underlying their RNA targets; they are not direct measures of individual cellular mechanisms and do not map one-to-one onto the canonical hallmarks of aging. The models were developed in older adults, so their applicability to younger populations remains to be established. Clinical testing and missingness differ from HRS; imputation was restricted to at most two of fourteen measurements per participant and was evaluated by masking and a more complete-data sensitivity analysis, although precision was lower for less frequently measured targets (Supplementary Figure S1). The disease analyses are cross-sectional and based on prevalent recorded diagnoses, so the associations cannot establish temporal order or causality. Because almost all chapter-analysis participants had diagnoses in at least two chapters and the index association attenuated after visit adjustment, the burden result partly reflects healthcare contact rather than the risk of multiple chronic diseases. HRS–clinical agreement reflects consistent direction rather than equivalent effect sizes. Given the large sample, clinical importance should be judged from effect sizes rather than the number of significant associations. Future studies could evaluate whether Aging Hallmarks scores estimated from blood tests are associated with subsequent disease incidence or mortality.

By anchoring RNA-derived Aging Hallmarks scores to routine blood tests, this work brings molecularly informed aging measures to approximately one million adults without transcriptomic profiling. Cohorts that combine omics with clinical blood measurements can therefore serve as bridges between molecular aging research and population health. As paired resources expand, they can support independent evaluation of additional molecular targets and a clearer understanding of how laboratory estimates relate to health over time.

## Methods

### Study design and participants

HRS is a longitudinal study of older adults in the United States.^6^ Model development and evaluation used paired RNASeq Count Data Release 1 (December 2025) and 2016 Venous Blood Study data, Final Version 3.0 (April 2025).^7,12^ Blood collection and laboratory assays are described in the accompanying protocol report.^13^ Laboratory models were applied unchanged to independent Oracle electronic health records; participants were not linked across populations. Aging Hallmarks comprises twelve transcriptomic age models and two separately defined immune-health and metabolic-health scores. The laboratory models estimate all fourteen targets; the Oracle disease analyses and overall acceleration index use only the twelve age-related dimensions. These gene-set-informed dimensions do not correspond one-to-one to the canonical hallmarks.

The HRS RNA release included 3,748 participants.^7^ Excluding four with discordant age or birth-year information left 3,744 participants aged 56–100 years. Participant-level allocation, stratified by age band, sex, race and Hispanic status, assigned 2,231 to training, 731 to validation and 782 to testing. Laboratory quality control retained 3,717 participants: 2,214, 725 and 778, respectively. Twenty-one households contributed participants to multiple subsets. HRS demographics and disease histories were obtained from the RAND HRS Longitudinal File 2022 (V1; May 2025), which includes early-release 2022 Core data.^14,15^ Analyses of the RNA subsample were unweighted.

Oracle analyses used Oracle Health Real-World Data, a resource of de-identified electronic health records.^16^ Study data were represented in the Observational Medical Outcomes Partnership common data model. The database version was dated March 1, 2026 in the study documentation. The index date was March 1, 2023. Blood measurements were selected from March 1, 2022 through the index date. Eligibility for score calculation, acceleration and disease analyses was assessed separately. Acceleration eligibility required age ≥50 years, known birth year, an observation period containing index and no recorded death on or before index. Age was index year minus birth year. HRS sex and Oracle recorded gender were retained as reported by each source.

### RNA processing and molecular models

Ensembl identifiers were mapped to HGNC symbols, unmapped rows removed and duplicate-symbol counts summed. Expression filtering using edgeR and age bands in the training sample retained 15,149 of 36,077 symbols. Trimmed mean of M-values normalization used a training reference and training-sample centering; log counts per million used a prior count of 3. Validation and test samples used the same reference.^17^

Starting gene sets comprised genes with nonzero coefficients in the original RNA models described by Wu et al. in a bioRxiv preprint.^18^ We expanded eight age-related gene sets with mapped human orthologs from the mortality modules of Tyshkovskiy et al.; four retained their original genes.^3^ This twelve-model collection, termed the expanded gene-set models, was fitted in HRS. Supplementary Methods and Table S6 describe the model origins and gene-set choices, including the exploratory mRNA-splicing assignment; Supplementary Data 11 provides the gene definitions and mappings.

Gaussian elastic-net regressions predicted age at the 2016 interview. For mixing parameters α=0.1, 0.5 and 0.9, training cross-validation selected the minimum-error penalty; validation mean absolute error (MAE) then selected α, with root mean squared error (RMSE) and coefficient count resolving ties. Test evaluation followed selection. Models used neither ComBat adjustment nor post hoc calibration. For comparison of chronological-age accuracy, models using the original gene sets were fitted with the same participant splits and modeling procedure.^19^

The immune-health and metabolic-health models were also described by Wu et al.^18^ Immune health used DESeq2 size-factor estimation and variance stabilization, with its original coefficients and rescaling.^20^ Metabolic health retained its original expression preprocessing and coefficients. Both retained reference-dependent preprocessing and native scales. All score directions were retained; higher intrinsic-capacity and resilience age scores do not signify better function.

### Laboratory models and performance evaluation

Separate elastic-net regressions used blood measurements to estimate the twelve HRS-fitted age scores and the immune-health and metabolic-health scores, without chronological age as a predictor. The full laboratory panel contained 49 candidate measurements represented by 50 predictors. Participants missing >20% of candidate measurements were excluded; candidate variables were assessed against a 20% training-missingness threshold. All panels used the same retained participants.

Raw versus log transformations were selected from training distributions. Missing transformed values were replaced by training medians and standardized using training means and standard deviations. Categories were defined in the training sample, with missing values replaced by the most frequent training category. Models evaluated α=0.1, 0.5 and 0.9; validation MAE selected α and λ along training-cross-validation penalty paths, with RMSE and cross-validation error resolving ties. Training targets were fitted RNA scores, not out-of-fold predictions; validation participants were shared across the molecular and laboratory stages.

Measurements were ranked by the Euclidean norm of their standardized coefficients, averaged across targets; indicators for a categorical measurement were treated as one group. Nested panels were compared with the full benchmark using mean per-target validation MAE ratios ≤1.05 and every target ratio ≤1.10. Ten measurements formed the smallest panel meeting these criteria; fourteen were evaluated as a larger alternative. For clinical application, a fourteen-measurement panel excluding cytomegalovirus IgG serostatus and including white blood cell count was selected.

The final panel comprised lymphocyte percentage, cystatin C, absolute neutrophils, monocyte percentage, NT-proBNP, alanine aminotransferase, neutrophil percentage, mean corpuscular volume, creatinine, total cholesterol, aspartate aminotransferase, absolute lymphocytes, blood urea nitrogen and white blood cell count. All used log(1+x) except neutrophil percentage and mean corpuscular volume. Cystatin C was expressed in mg/L; NT-proBNP in pg/mL; aminotransferases in U/L; mean corpuscular volume in fL; and creatinine, total cholesterol and blood urea nitrogen in mg/dL. Leukocyte percentages and absolute counts used percent and 10⁹/L, respectively.

For participant i and target k, the laboratory estimate was the target-specific intercept plus the sum, across fourteen measurements, of the coefficient multiplied by the transformed and standardized measurement. Standardization subtracted the HRS training mean and divided by the training SD. These transformations, centers, scales and coefficients were applied unchanged in Oracle. HRS development and test evaluation replaced missing measurements with the corresponding transformed training medians before standardization, whereas Oracle used the target-specific procedure described below. Coefficients, transformations and standardization parameters are provided in Supplementary Data 10.

RNA-model accuracy against chronological age and laboratory agreement with RNA-derived scores were evaluated using Pearson R and MAE. Panel comparisons averaged per-target MAE ratios so that scores with different scales contributed equally. Errors for immune-health and metabolic-health scores retained their native units. Laboratory test performance was assessed in the 778 participants withheld from model selection, using the original quality-control criteria, fixed coefficients and training preprocessing parameters without refitting. Chronological-age associations were also described using Pearson correlations for RNA-derived scores in 782 held-out participants and for laboratory predictions in the 778 retained after laboratory quality control (Figure 2b–c). Chronological-age MAE, in years, is reported only for the twelve age-scale scores. Additional prediction metrics are described in the Supplementary Methods.

### HRS prevalent-disease analyses

The expanded gene-set RNA models and the immune-health and metabolic-health scores were examined against eight wave-13 self-reported ever-diagnosed conditions: hypertension, diabetes, cancer, lung disease, heart disease, stroke, psychiatric disease and arthritis. Scores were age-residualized and standardized in the full cohort; logistic models adjusted for age and sex. Benjamini–Hochberg (BH) adjustment treated seven selected pairs and the remaining 105 pairs as separate families. A global 112-pair descriptive adjustment supported cross-population comparison.^21^ Sensitivities excluded ages ≥85 years, added race, used age splines or age-band effects, or restricted estimation to test participants while retaining full-cohort residualization.

### Clinical laboratory harmonization and imputation

Laboratory concepts and units were mapped to HRS measurements before selecting each participant’s latest valid value within the window. Leukocyte percentages required compatible percentage units; absolute counts used 10⁹/L. Incompatible or missing units and values outside defined plausibility limits were excluded. Panels could combine measurements from different dates.

Participants required at least twelve of fourteen valid observed laboratory measurements before imputation. For each missing target, donors required ≥12/14 originally observed measurements, including that target. Distance was the mean squared difference in HRS-standardized measurements across at least ten measurements originally observed in both participants. A participant could not serve as their own donor. Ten neighbors were selected independently for each target, ordered by distance then participant identifier, and their standardized target values averaged uniformly. Neither imputed measurements nor demographics, diagnoses or outcomes entered neighbor selection. Each imputed value required ten eligible donors.

Candidate search was approximate. Donors were grouped by original missingness pattern; groups of ≤1,500 were searched directly, and larger groups were partitioned using balanced binary trees based on median values of measurements shared by the recipient and all members of the group. Candidates from selected leaves and directly searched groups were combined and ranked. Participants with at least thirteen observed measurements formed a more complete subset of the same scored population; their laboratory scores were unchanged.

A paired masking evaluation compared target-specific with complete-donor imputation. Sixty participants with complete measurements and 500 with thirteen observed measurements, selected at random, were excluded from evaluation donor pools. Complete participants received one single-target and one empirical paired mask; naturally incomplete participants received one additional mask following conditional empirical pair frequencies. The 620 panels contained 680 hidden observed values. Complete-panel score references were available for 120 panels from sixty participants, before acceleration calibration. Error measures included bias, MAE, RMSE, rank agreement and variance. Participant-bootstrap 95% percentile intervals used 1,000 replicates, keeping repeated masks together; comparisons with <20 participants were considered sparse. A bounded exhaustive-search comparison assessed approximation. All eligible donors were included in final cohort scoring; method selection was independent of disease significance.

### Acceleration measures

For each age-scale pillar, the expected score was the median among same-age peers. Strata progressively broadened combinations of recorded gender, race, ethnicity, observed-measurement count and measurement recency. The first four levels required ≥500 participants; the final age-only level had no minimum. The dimensionless index averaged twelve standardized pillar residuals.

The primary acceleration cohort, comprising participants with at least twelve observed measurements, supplied residual centering and scaling and the tenth and ninetieth percentiles defining slow, average and accelerated groups. Descriptive analyses of the more complete subset recalculated peer medians within participants with at least thirteen observed measurements while retaining the primary cohort’s scaling and thresholds. Their acceleration values could therefore differ despite identical laboratory scores. Chapter sensitivity analyses restricted the primary cohort’s calibrated exposures to this subset without recalibration. Calibration was checked using score–age correlations.

### Disease associations and cross-population comparison

Eight-disease eligibility additionally required male/female recorded coding and ≥365 prior observable days. Thirteen exposures—the index and twelve pillars—were standardized in the eligible cohort. Logistic models adjusted for age, recorded sex/gender, race, ethnicity, prior observation years, observed-measurement count and recency. Disease history included all diagnoses recorded up to the index date, with no earliest-date limit. Stroke included transient ischemic attack; heart disease used a broad definition; lung disease excluded asthma. Sensitivities required two diagnoses ≥30 days apart or narrower definitions for seven diseases, excluding cancer. Primary, repeated-diagnosis and narrow-definition BH families contained 104, 104 and 91 tests.

Chapter analyses used vocabulary-confirmed direct ICD-10/ICD-10-CM codes for chapters I– XIV and XVII, from observation-period start through index. Unknown gender was retained. Logistic models adjusted for age, age squared, observation years and recorded gender. Each of twelve pillars was examined across fifteen chapters. Primary, repeated-diagnosis, alternative diagnosis-mapping and more-complete-subset analyses each formed a separate 180-test BH family. Repeated diagnoses required ≥2 dates separated by ≥30 days within a chapter, potentially involving different codes. Mapping sensitivity accepted a reviewed standardized-concept chapter when a direct code was unavailable.

Index models examined fifteen chapters and ≥2 recorded chapters under six conditions: primary, visit-adjusted, race/ethnicity-adjusted, repeated diagnoses, alternative diagnosis mapping and restriction to participants with at least thirteen observed measurements. No additional index false-discovery-rate family was applied. Chapter pillar effects were per reference pillar SD, and index effects per one-unit increase in the index; eight-disease effects were per eligible-cohort SD.

Cross-population comparison matched twelve pillars across eight diseases, yielding 96 associations. HRS estimates used RNA-derived scores and self-reported diagnoses in 3,744 participants, adjusting for age and sex. Oracle estimates used laboratory-derived scores and recorded diagnoses in 990,343 participants, with the covariates above. Pearson correlation of log odds ratios, Spearman correlation and direction agreement described concordance. Significance indicators used the HRS 112-test descriptive and Oracle 104-test primary BH families. Immune-health and metabolic-health scores and the clinical cohort’s overall index were excluded. Comparisons described association profiles across the populations rather than testing equivalence of individual effect estimates.

### Clinical PhenoAge

Clinical PhenoAge combined chronological age with albumin, creatinine, glucose, C-reactive protein (CRP), lymphocyte percentage, mean corpuscular volume, red cell distribution width, alkaline phosphatase and white blood cell count, using the published formula with CRP expressed in mg/dL. CRP values recorded in mg/L were divided by ten before logarithmic transformation.^8,9,22^ Acceleration was PhenoAge minus (−2.4964676497 + 1.1707922967 × chronological age), in years.

The index date and laboratory window matched Aging Hallmarks. Expansion to participants with eight observed biomarkers required ages 20–84 and imputation from ten nearest neighbors with all nine biomarkers observed, using approximate search in balanced groups and equal donor weights. Masked validation required score MAE ≤3 years, absolute bias ≤1 year, ninetieth-percentile absolute error ≤7 years, MAE ≤90% of the age-band median benchmark, acceleration Spearman correlation ≥0.90, acceleration variance ratio 0.90–1.10 and invalid predictions ≤1%. Complete cases provided the reference population. Participants with imputed albumin or lymphocyte percentage were included when the target met all criteria; participants with imputed CRP were analyzed separately as a sensitivity.

Morbidity eligibility required ≥365 prior observable days. Diagnoses were ascertained within observed history using the fifteen chapters. Logistic models with population-by-acceleration interactions estimated effects per five acceleration years, adjusting for age, age squared, gender, observation years and population main effects. BH adjustment covered fifteen chapter effects separately by population and sensitivity analysis, excluding the ≥2-chapter endpoint. Sensitivities examined repeated diagnoses, mapping, visits, central-99% acceleration, demographics and CRP multipliers. PhenoAge and Aging Hallmarks populations were separately defined; no common-cohort comparison was performed.

### Statistical reporting

We report effect estimates and 95% confidence intervals, with q<0.05 within each specified BH family. Association intervals condition on the constructed scores and do not propagate model-development or imputation uncertainty. Analyses used R for molecular/laboratory modeling and Python and Oracle SQL for clinical analyses. Model specifications include coefficients, transformations and input definitions; data/code access is described in the availability statements.

## Data availability

The RAND HRS Longitudinal File 2022 (V1) is available through HRS after user registration.^14,15^ RNASeq Count Data Release 1 and the 2016 Venous Blood Study, Final Version 3.0, require approval through the HRS Sensitive Health Data application process.^7,12^ Oracle Health Real-World Data is available to authorized users through Oracle.^16^ Aggregate association results and model specifications accompany the supplementary information.

## Code availability

Analysis code has not yet been publicly released. Laboratory-model coefficients and preprocessing specifications are provided in Supplementary Data 10.

## Acknowledgments

The Health and Retirement Study is supported by the National Institute on Aging (U01AG009740 and R01AG073289) and conducted by the University of Michigan. The RAND HRS Longitudinal File was developed by the RAND Center for the Study of Aging with support from the National Institute on Aging and the Social Security Administration. The analyses include early-release 2022 HRS Core data incorporated in the RAND HRS Longitudinal File 2022 (V1); these provisional observations may contain errors subject to correction in the final release.

Data in Oracle Health Real-World Data is extracted from the EMR of hospitals with which Oracle has a data use agreement. Encounters may include pharmacy, clinical and microbiology laboratory, admission, and billing information from affiliated patient care locations. All admissions, medication orders and dispensing, laboratory orders and specimens are date and time stamped, providing a temporal relationship between treatment patterns and clinical information. Oracle has established Health Insurance Portability and Accountability Act-compliant operating policies to establish de-identification for Oracle Health Real-World Data.

We thank Anna Rychkova and Kevin Schneider for contributing the original molecular signatures used in the Aging Hallmarks models.

## Author contributions

F.W. conceived and designed the study, developed the HRS-based RNA and laboratory models, performed data processing, statistical analyses and validation, prepared the figures, and wrote the original manuscript. D.F. supervised the study and acquired funding. All authors critically reviewed and revised the manuscript, approved the final version, and agreed to be accountable for their contributions.

## Competing interests

D.F. is a co-founder of Cosmica Biosciences, a company that studies altered biological aging in spaceflight and microgravity exposures. F.W. is a stakeholder in Cosmica Biosciences.

## References

1. López-Otín C, Blasco MA, Partridge L, Serrano M, Kroemer G. Hallmarks of aging: An expanding universe. Cell. 2023;186:243–278. doi:10.1016/j.cell.2022.11.001. Article.

2. Peters MJ, Joehanes R, Pilling LC, et al. The transcriptional landscape of age in human peripheral blood. Nature Communications. 2015;6:8570. doi:10.1038/ncomms9570. Article.

3. Tyshkovskiy A, Kholdina D, Davitadze M, et al. Universal transcriptomic hallmarks of mammalian ageing and mortality. Nature. 2026;654:173–188. doi:10.1038/s41586-026-10542-3. Article.

4. Oh HS, Rutledge J, Nachun D, et al. Organ aging signatures in the plasma proteome track health and disease. Nature. 2023;624:164–172. doi:10.1038/s41586-023-06802-1. Article.

5. Ding DY, Bot VA, Chen KL, et al. Plasma proteomic signatures of cellular aging predict human disease. Nature Medicine. 2026;32:2060–2072. doi:10.1038/s41591-026-04446-y. Article.

6. Sonnega A, Faul JD, Ofstedal MB, Langa KM, Phillips JWR, Weir DR. Cohort Profile: the Health and Retirement Study (HRS). International Journal of Epidemiology. 2014;43(2):576–585. doi:10.1093/ije/dyu067. Article.

7. Seshadri G, Smith T, Klopack E, Crimmins EM, Thyagarajan BT, Faul JD. RNASeq Count Data from the 2016 Health and Retirement Study Venous Blood Study (VBS) – Release 1. Ann Arbor, MI: Survey Research Center, Institute for Social Research, University of Michigan; December 2025. Release 1 documentation; RNA data and access information.

8. Levine ME, Lu AT, Quach A, et al. An epigenetic biomarker of aging for lifespan and healthspan. Aging (Albany NY). 2018;10:573–591. doi:10.18632/aging.101414. Article.

9. Liu Z, Kuo PL, Horvath S, Crimmins E, Ferrucci L, Levine M. A new aging measure captures morbidity and mortality risk across diverse subpopulations from NHANES IV: A cohort study. PLoS Medicine. 2018;15:e1002718. doi:10.1371/journal.pmed.1002718. Article.

10. Lu AT, Quach A, Wilson JG, et al. DNA methylation GrimAge strongly predicts lifespan and healthspan. Aging (Albany NY). 2019;11:303–327. doi:10.18632/aging.101684. Article.

11. Sun BB, Chiou J, Traylor M, et al. Plasma proteomic associations with genetics and health in the UK Biobank. Nature. 2023;622:329–338. doi:10.1038/s41586-023-06592-6. Article.

12. Health and Retirement Study. 2016 Venous Blood Study (VBS), Final Version 3.0 [dataset]. Ann Arbor, MI: University of Michigan; April 2025. Produced and distributed with National Institute on Aging support (U01AG009740). doi:10.7826/ORTM1684. Dataset and access information.

13. Crimmins E, Faul J, Thyagarajan B, Weir D. Venous blood collection and assay protocol in the 2016 Health and Retirement Study: 2016 Venous Blood Study (VBS). Ann Arbor, MI: Survey Research Center, University of Michigan; April 2025. Collection and assay documentation.

14. Health and Retirement Study. RAND HRS Longitudinal File 2022 (V1) [public-use dataset]. Ann Arbor, MI: University of Michigan; May 2025. Produced and distributed with National Institute on Aging funding (U01AG009740 and R01AG073289). HRS dataset and documentation.

15. RAND Center for the Study of Aging. RAND HRS Longitudinal File 2022 (V1) [dataset]. Santa Monica, CA: RAND; May 2025. Developed with National Institute on Aging (U01AG009740 and R01AG073289) and Social Security Administration support. RAND data product; 2022 V1 documentation.

16. Oracle. Oracle Health Real-World Data. In: Oracle Life Sciences AI Data Platform User Guide, Introduction. Official resource description and access information.

17. Robinson MD, Oshlack A. A scaling normalization method for differential expression analysis of RNA-seq data. Genome Biology. 2010;11:R25. doi:10.1186/gb-2010-11-3-r25. Article.

18. Wu F, Chebykin A, Rychkova A, et al. Simulated Microgravity Recapitulates Aspects of Biological Aging in Humans. bioRxiv [Preprint]. Version 1, posted March 5, 2026. doi:10.64898/2026.03.03.709404. Preprint.

19. Friedman J, Hastie T, Tibshirani R. Regularization Paths for Generalized Linear Models via Coordinate Descent. Journal of Statistical Software. 2010;33(1):1–22. doi:10.18637/jss.v033.i01. Article.

20. Love MI, Huber W, Anders S. Moderated estimation of fold change and dispersion for RNA-seq data with DESeq2. Genome Biology. 2014;15:550. doi:10.1186/s13059-014-0550-8. Article.

21. Benjamini Y, Hochberg Y. Controlling the False Discovery Rate: A Practical and Powerful Approach to Multiple Testing. Journal of the Royal Statistical Society Series B (Methodological). 1995;57:289–300. doi:10.1111/j.2517-6161.1995.tb02031.x. Article.

22. Liu Z, Kuo PL, Horvath S, Crimmins E, Ferrucci L, Levine M. Correction: A new aging measure captures morbidity and mortality risk across diverse subpopulations from NHANES IV: A cohort study. PLoS Medicine. 2019;16:e1002760. doi:10.1371/journal.pmed.1002760. Equation correction.

