## Supplementary Information for "Aging Hallmarks links transcriptomic aging with blood biomarkers and population disease patterns"

*** Corresponding author:** David Furman, PhD, Professor, Buck Institute for Research on Aging, Novato, CA 94945, USA. Email: dfurman@buckinstitute.org; furmand@stanford.edu.


This supplement contains additional results, laboratory specifications and association tables. Abbreviations: OR, odds ratio; CI, confidence interval; SD, standard deviation; MAE, mean absolute error; RMSE, root mean squared error; FDR, false discovery rate; BH, Benjamini–Hochberg; TIA, transient ischemic attack; CRP, C-reactive protein; WBC, white blood cell count; CMV, cytomegalovirus; NT-proBNP, N-terminal pro-B-type natriuretic peptide. Analytical methods, dataset editions and data-source citations are described in the main manuscript. The supplementary data files contain complete estimates, uncertainty and sample sizes for the analyses summarized below. A data description explains the model groups, effect units and table fields.

#### Supplementary Methods. HRS demographic source details

Primary HRS demographic information came from the RAND HRS Longitudinal File 2022 (V1). Age and birth-year checks also used 2016 Core variables distributed in the RAND HRS 2016 Fat File.

#### Supplementary Methods. RNA-model origins and translation to clinical blood measurements

The original RNA models were described by Wu et al.[1] Most dimensions used gene-set-restricted elastic-net age models developed from GTEx whole-blood RNA sequencing. Immune health used a two-stage model linking gene expression to cell proportions and then to age, with OneK1K as the cell-composition reference. Metabolic health first linked METAFlux-estimated reaction fluxes to age and then used enzyme expression to estimate the resulting age residuals.[1]

In the present study, genes with nonzero coefficients in the original age models supplied the starting gene sets. Eight dimensions incorporated additional human orthologs from the mortality-related modules of Tyshkovskiy et al.; four retained the original genes (Supplementary Table S6).[2] These twelve age models were fitted in HRS using the expression processing and training/validation procedures described in the main Methods. The immune-health and metabolic-health models retained their separate definitions, coefficients and preprocessing. The earlier study's GTEx-referenced, ComBat-adjusted application was not the preprocessing used to fit the HRS age models.

The HRS chronological-age comparison used original gene-set models fitted with the same participant splits and modeling procedure as the expanded gene-set models. These comparators are distinct from the previously developed RNA models. Laboratory regressions then estimated all fourteen RNA-derived targets from the blood measurements. The selected fourteen-measurement panel included white blood cell count and was applied unchanged to Oracle; only its twelve age-related outputs contributed to clinical disease analyses and the overall acceleration index.

#### Supplementary Methods. Prediction-performance measures

RNA-model accuracy was evaluated against chronological age, and laboratory-model agreement against RNA-derived scores. Pearson R and MAE are reported in the main manuscript. Additional metrics include Spearman correlation, root mean squared error (RMSE), bias and predictive $R^2$. Predictive $R^2$ is defined as $1 - SSE/SST$, where SSE is the sum of squared prediction errors and SST is the sum of squared deviations of the observed target values from their sample mean. It is distinct from the squared Pearson correlation. For the final fourteen-measurement laboratory model containing WBC, mean predictive $R^2$ across the fourteen RNA-derived scores was 0.344 in the 778 held-out participants. Target-specific values are given in Supplementary Table S1 and Supplementary Data 12a. The mean MAE ratio is the mean of the target-specific ratios, rather than the ratio of mean MAEs. Chronological-age correlations are reported separately for RNA-derived scores in 782 held-out participants (Figure 2b) and for laboratory predictions in the 778 participants retained after laboratory quality control (Figure 2c; Supplementary Data 12b). The complete laboratory-score chronological-age scatterplots are shown in Supplementary Figure S6.

### Supplementary Table S1. Laboratory measurements and prediction of RNA-derived scores

**a. Laboratory measurements and transformations.** Model coefficients and preprocessing constants are provided in Supplementary Data 10.

| Laboratory measurement | HRS identifier | Measurement unit | Transformation |
| --- | --- | --- | --- |
| Lymphocyte percentage | plymp | % | log(1+x) |
| Cystatin C | pcysc | mg/L | log(1+x) |
| Absolute neutrophils | paneu | $10^9$/L | log(1+x) |
| Monocyte percentage | pmono | % | log(1+x) |
| NT-proBNP | pntbnpe | pg/mL | log(1+x) |
| Alanine aminotransferase | palt | U/L | log(1+x) |
| Neutrophil percentage | pneut | % | Untransformed |
| Mean corpuscular volume | pmcv | fL | Untransformed |
| Creatinine | pcr | mg/dL | log(1+x) |
| Total cholesterol | pchol | mg/dL | log(1+x) |
| Aspartate aminotransferase | past | U/L | log(1+x) |
| Absolute lymphocytes | palym | $10^9$/L | log(1+x) |
| Blood urea nitrogen | pbun | mg/dL | log(1+x) |
| White blood cell count | pwbc | $10^9$/L | log(1+x) |

**b. Agreement with fourteen RNA-derived targets in 778 held-out participants.**

| Target dimension | Pearson R | Predictive $R^2$ | MAE, target units | Included in Oracle index |
| --- | --- | --- | --- | --- |
| Chronic inflammation | 0.615 | 0.377 | 3.736 | Yes |
| Epigenetics | 0.575 | 0.330 | 3.548 | Yes |
| Immune health | 0.516 | 0.265 | 5.471 | No; separate scale |
| Intracellular communication | 0.632 | 0.399 | 3.243 | Yes |
| Intrinsic capacity | 0.582 | 0.338 | 3.843 | Yes |
| Metabolic health | 0.350 | 0.120 | 1.480 | No; separate scale |
| Mitochondria | 0.646 | 0.417 | 3.150 | Yes |
| Nutrient sensing | 0.620 | 0.383 | 2.537 | Yes |
| Proteostasis | 0.604 | 0.364 | 2.691 | Yes |
| Resilience | 0.621 | 0.382 | 3.667 | Yes |
| Senescence | 0.641 | 0.409 | 3.245 | Yes |
| Stem-cell exhaustion | 0.599 | 0.358 | 3.432 | Yes |
| Telomere | 0.543 | 0.288 | 1.768 | Yes |
| Transcriptomic age | 0.622 | 0.386 | 4.134 | Yes |

The twelve age-scale targets are expressed on their RNA models' predicted-age scales; their laboratory errors quantify agreement with those targets, rather than error against chronological age. Immune and metabolic health retain their original units. These results correspond to Figure 2a and the final panel containing white blood cell count. Full-precision metrics, including RMSE and target-specific MAE ratios versus the full panel, are provided in Supplementary Data 12a.

#### Supplementary Table S2. Eight-disease index associations and diagnosis-definition sensitivities

##### a. Primary estimates, N=990,343.

| Disease | Cases | OR per eligible-cohort SD | 95% CI |
| --- | --- | --- | --- |
| Arthritis | 465,915 | 1.045 | 1.041–1.050 |
| Cancer | 165,583 | 1.252 | 1.246–1.258 |
| Diabetes | 331,289 | 1.147 | 1.142–1.152 |
| Heart disease | 388,260 | 1.544 | 1.536–1.551 |
| High blood pressure | 709,926 | 1.220 | 1.214–1.226 |
| Lung disease | 150,682 | 1.429 | 1.422–1.436 |
| Psychiatric disease | 373,870 | 1.108 | 1.104–1.113 |
| Stroke/TIA | 49,095 | 1.154 | 1.144–1.163 |

##### b. Diagnosis-definition sensitivities, N=990,343.

| Disease group | Repeated-diagnosis OR per SD (95% CI) | Narrow-definition OR per SD (95% CI) |
| --- | --- | --- |
| Arthritis | 1.045 (1.041–1.050) | 1.049 (1.045–1.054) |
| Cancer | 1.268 (1.261–1.275) | Not defined |
| Diabetes | 1.133 (1.128–1.138) | 1.145 (1.140–1.150) |
| Heart disease | 1.540 (1.533–1.548) | 1.717 (1.708–1.725) |
| High blood pressure | 1.151 (1.146–1.156) | 1.205 (1.199–1.211) |
| Lung disease | 1.431 (1.423–1.439) | 1.439 (1.432–1.447) |
| Psychiatric disease | 1.076 (1.071–1.080) | 1.107 (1.102–1.112) |
| Stroke group | 1.104 (1.088–1.120) | 1.261 (1.242–1.281) |

Models adjusted for age, recorded sex/gender, race, ethnicity, prior observation years, originally observed laboratory count and measurement recency. The primary stroke definition includes TIA; the narrow-scope sensitivity uses the more restricted stroke definition. Repeated diagnoses require dates separated by at least thirty days. Case counts vary by definition. Primary, repeated-diagnosis and narrow-definition estimates belong to the complete 104-test, 104-test and 91-test BH families, respectively; no additional eight-test correction was introduced.

#### Supplementary Table S3. Fifteen-chapter index associations and sensitivities

##### a. Primary overall-index estimates, N=1,017,523.

| Chapter | Recorded disease category | Cases | Recorded prevalence | Index OR per one index unit (95% CI) |
| --- | --- | --- | --- | --- |
| I | Certain infectious and parasitic diseases | 320,972 | 31.54% | 1.268 (1.263–1.274) |
| II | Neoplasms | 354,283 | 34.82% | 1.094 (1.090–1.099) |
| III | Diseases of the blood and blood-forming organs and immune disorders | 352,837 | 34.68% | 1.566 (1.559–1.573) |
| IV | Endocrine, nutritional and metabolic diseases | 906,959 | 89.13% | 1.079 (1.072–1.087) |
| V | Mental and behavioural disorders | 496,629 | 48.81% | 1.205 (1.200–1.210) |
| VI | Diseases of the nervous system | 533,939 | 52.47% | 1.206 (1.201–1.211) |
| VII | Diseases of the eye and adnexa | 238,778 | 23.47% | 1.035 (1.030–1.040) |
| VIII | Diseases of the ear and mastoid process | 253,585 | 24.92% | 0.943 (0.938–0.947) |
| IX | Diseases of the circulatory system | 811,742 | 79.78% | 1.378 (1.370–1.387) |
| X | Diseases of the respiratory system | 590,169 | 58.00% | 1.245 (1.239–1.250) |
| XI | Diseases of the digestive system | 649,579 | 63.84% | 1.146 (1.141–1.151) |
| XII | Diseases of the skin and subcutaneous tissue | 423,438 | 41.61% | 1.103 (1.099–1.108) |
| XIII | Diseases of the musculoskeletal system and connective tissue | 790,797 | 77.72% | 1.055 (1.050–1.060) |
| XIV | Diseases of the genitourinary system | 629,375 | 61.85% | 1.311 (1.305–1.317) |
| XVII | Congenital malformations, deformations and chromosomal abnormalities | 62,847 | 6.18% | 1.216 (1.207–1.225) |
| ≥2 chapters | At least two chapters | 976,274 | 95.95% | 1.233 (1.219–1.247) |

##### b. Pillar sensitivity analyses.

| Pillar analysis | N | Associations / $q<0.05$ | Log-OR correlation with primary | Direction agreement |
| --- | --- | --- | --- | --- |
| Primary analysis | 1,017,523 | 180 / 180 | — | — |
| Repeated diagnoses | 1,017,523 | 180 / 180 | 0.961 | 100% |
| Alternative diagnosis mapping | 1,017,523 | 180 / 180 | 0.999 | 100% |
| At least thirteen observed measurements | 47,114 | 180 / 171 | 0.868 | 100% |

##### c. Overall-index associations with at least two chapters across all six analyses.

| Analysis | Cases / N | OR per one index unit (95% CI) |
| --- | --- | --- |
| Primary analysis | 976,274 / 1,017,523 | 1.233 (1.219–1.247) |
| Additional visit adjustment | 976,274 / 1,017,523 | 1.131 (1.117–1.145) |
| Additional race/ethnicity adjustment | 976,274 / 1,017,523 | 1.238 (1.223–1.252) |
| Repeated diagnoses | 884,896 / 1,017,523 | 1.129 (1.122–1.137) |
| Alternative diagnosis mapping | 981,620 / 1,017,523 | 1.235 (1.220–1.251) |
| At least thirteen observed measurements | 46,688 / 47,114 | 1.439 (1.315–1.574) |

Primary adjustment was age, age squared, prior observation years and recorded gender, including unknown gender. Visit and race/ethnicity adjustments were separate scenarios. The primary cohort comprises participants with at least twelve observed laboratory measurements. The more complete subset retains the primary cohort's calibrated exposures and includes participants with at least thirteen observed measurements; these sensitivity analyses do not use the separately recalibrated descriptive acceleration values. Each pillar analysis has its own 180-test Benjamini–Hochberg (BH) family. No additional FDR adjustment was applied to the index estimates. The burden endpoint counts recorded chapters and includes acute and chronic conditions.

##### Supplementary Table S4. Clinical PhenoAge populations and recorded chapter burden

| Population | Scored N | Mean PhenoAge (SD), years in scored population | Morbidity N | OR for ≥2 chapters per five acceleration years (95% CI) |
| --- | --- | --- | --- | --- |
| Complete cases | 398,541 | 64.44 (26.80) | 330,696 | 1.170 (1.160–1.180) |
| Albumin/lymphocyte imputed | 125,555 | 61.70 (25.48) | 105,600 | 1.267 (1.246–1.287) |
| CRP imputed | 2,926,027 | 56.77 (23.56) | 2,338,195 | 1.087 (1.084–1.090) |

Descriptive statistics refer to scored populations; morbidity populations additionally require at least 365 prior observable days. ORs are per five acceleration years, from models with population-specific slopes adjusted for age, age squared, recorded gender, prior observation and population main effects. These populations are distinct from those used for Aging Hallmarks.

#### Supplementary Table S5. Laboratory-panel comparison with the full laboratory panel

| Laboratory panel | Mean validation MAE ratio | Largest validation MAE ratio | Mean test MAE ratio |
| --- | --- | --- | --- |
| Ten measurements including CMV serostatus | 1.0451 | 1.0871 | 1.0567 |
| Fourteen measurements including CMV serostatus | 1.0312 | 1.0717 | 1.0430 |
| Final fourteen measurements including WBC | 1.0464 | 1.0787 | 1.0586 |

Ratios compare target-specific MAE against the full laboratory panel in common participants and are then averaged across targets. The largest ratio describes the least favorable target in validation. CMV denotes cytomegalovirus and WBC white blood cell count. Full target-specific comparisons are supplied in Supplementary Data 9.

#### Supplementary Table S6. RNA target groups and their use in the present study

| RNA target group | Dimensions | Gene-set or model definition | HRS evaluation and clinical use |
| --- | --- | --- | --- |
| Expanded age-related gene sets | Chronic inflammation; epigenetics; intracellular communication; mitochondria; nutrient sensing; proteostasis; senescence; transcriptomic age | Nonzero-coefficient genes from the original models plus mapped genes from Tyshkovskiy mortality modules | Age models fitted in HRS; laboratory estimates included in Oracle disease analyses and the overall index |
| Unchanged age-related gene sets | Intrinsic capacity; resilience; stem-cell exhaustion; telomere | Original nonzero-coefficient gene sets retained, without module expansion | Age models fitted in HRS; laboratory estimates included in Oracle disease analyses and the overall index |
| Separately defined immune-health score | Immune health | Original cell-composition-based model, with its expression preprocessing and rescaling retained | Laboratory target; excluded from Oracle disease analyses and the overall index |
| Separately defined metabolic-health score | Metabolic health | Original metabolic-flux-informed enzyme-expression model and preprocessing retained | Laboratory target; excluded from Oracle disease analyses and the overall index |

“Expanded gene-set models” names the twelve-model collection, with expansion limited to eight dimensions. The epigenetics group includes an exploratory assignment of mRNA-splicing genes. The original model descriptions and additional module source are cited separately.[1,2] Supplementary Data 11 contains the full gene definitions and mappings; Supplementary Data 10 contains the laboratory coefficients, transformations and standardization parameters.

### Supplementary Figure S1. Empirical imputation accuracy

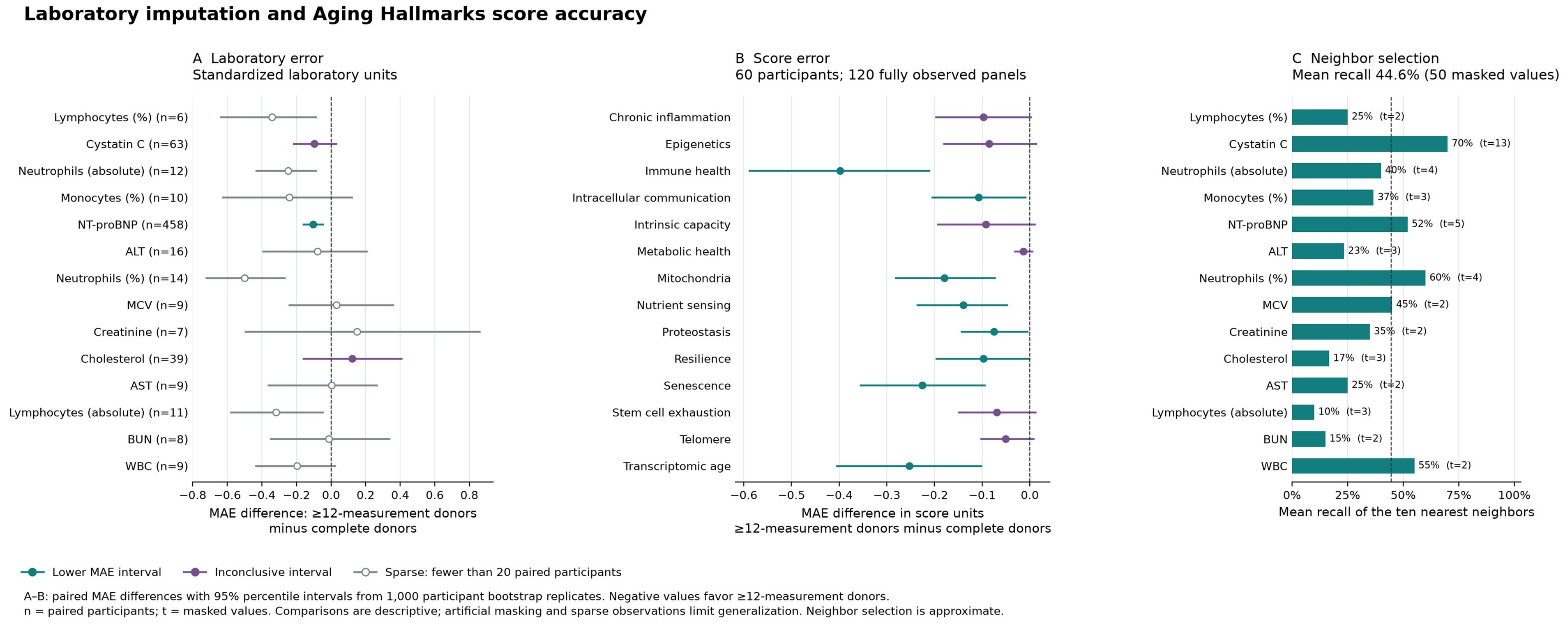


**Supplementary Figure S1.** (a–b) Differences in MAE between target-specific and complete-donor imputation for laboratory measurements and laboratory-derived scores. Negative values favor target-specific donors. Intervals are 95% participant-bootstrap percentile intervals from 1,000 replicates, keeping repeated masks together; these descriptive comparisons were not adjusted for multiplicity. Laboratory errors are standardized; score errors retain target units. Hollow markers denote fewer than twenty paired participants. Score comparisons use 120 masked panels from sixty participants with complete measurements before acceleration calibration. (c) Overlap between the ten neighbors selected by approximate and exhaustive searches in a bounded comparison, by target. Supplementary Data 8 provides target-specific and subgroup estimates and sample-size indicators.

The paired NT-proBNP RMSE difference was −0.113 standardized units (95% participant-bootstrap interval −0.174 to −0.051; 458 participants). For the fourteen laboratory scores, eleven RMSE intervals favored target-specific imputation and the remaining comparisons were inconclusive (Supplementary Data 8).

### Supplementary Figure S2. Pillar and overall-index associations with eight diseases

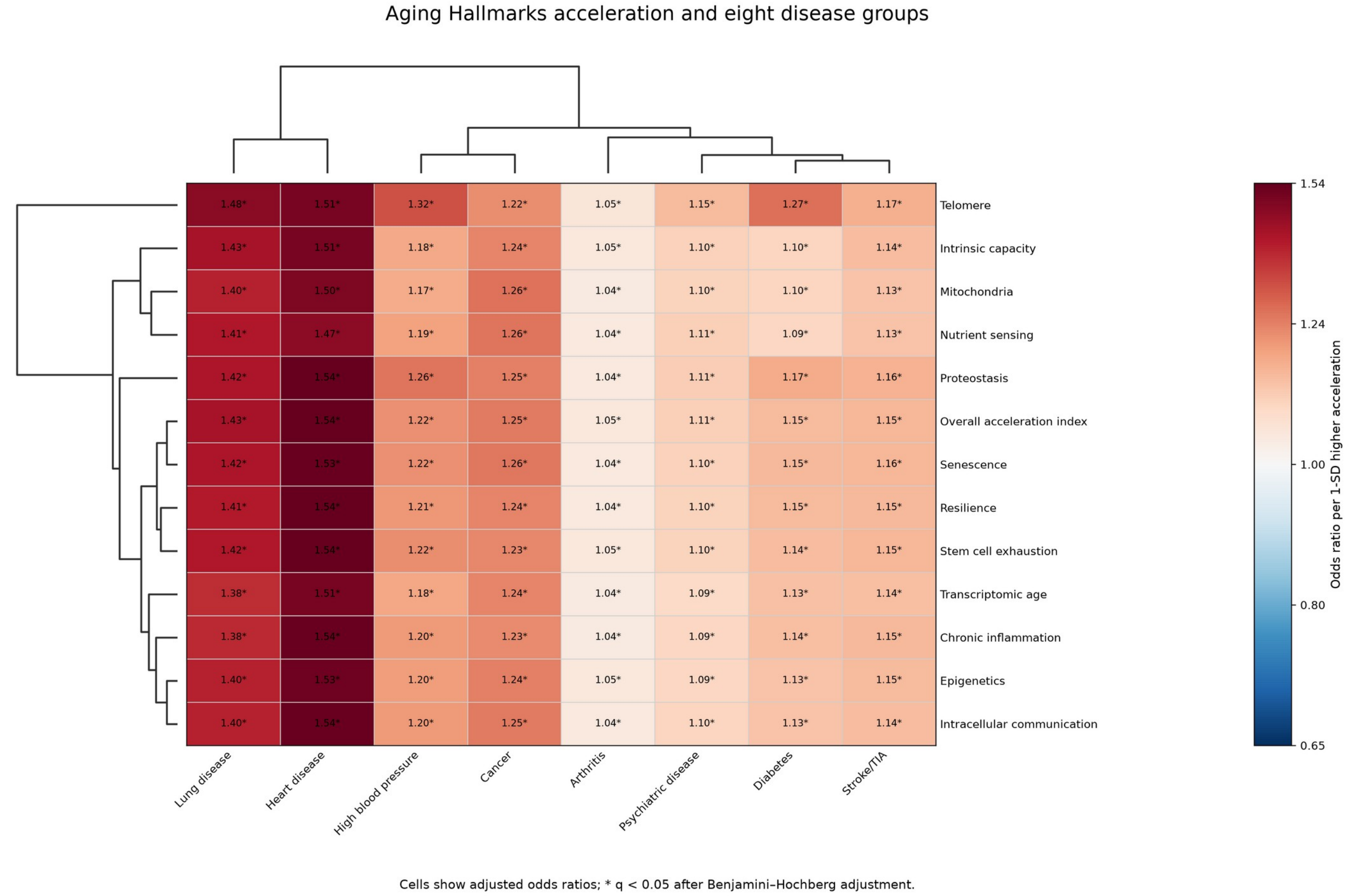



**Supplementary Figure S2.** ORs for thirteen exposures across eight diseases in 990,343 participants, per eligible-cohort SD. Models adjusted for age, recorded sex/gender, race, ethnicity, prior observation, observed-measurement count and recency. Stars indicate $q<0.05$ in the 104-test primary BH family. Stroke/TIA includes transient ischemic attack. Complete estimates and sensitivities appear in Supplementary Data 1–2.

### Supplementary Figure S3. Paired HRS and clinical disease-association profiles

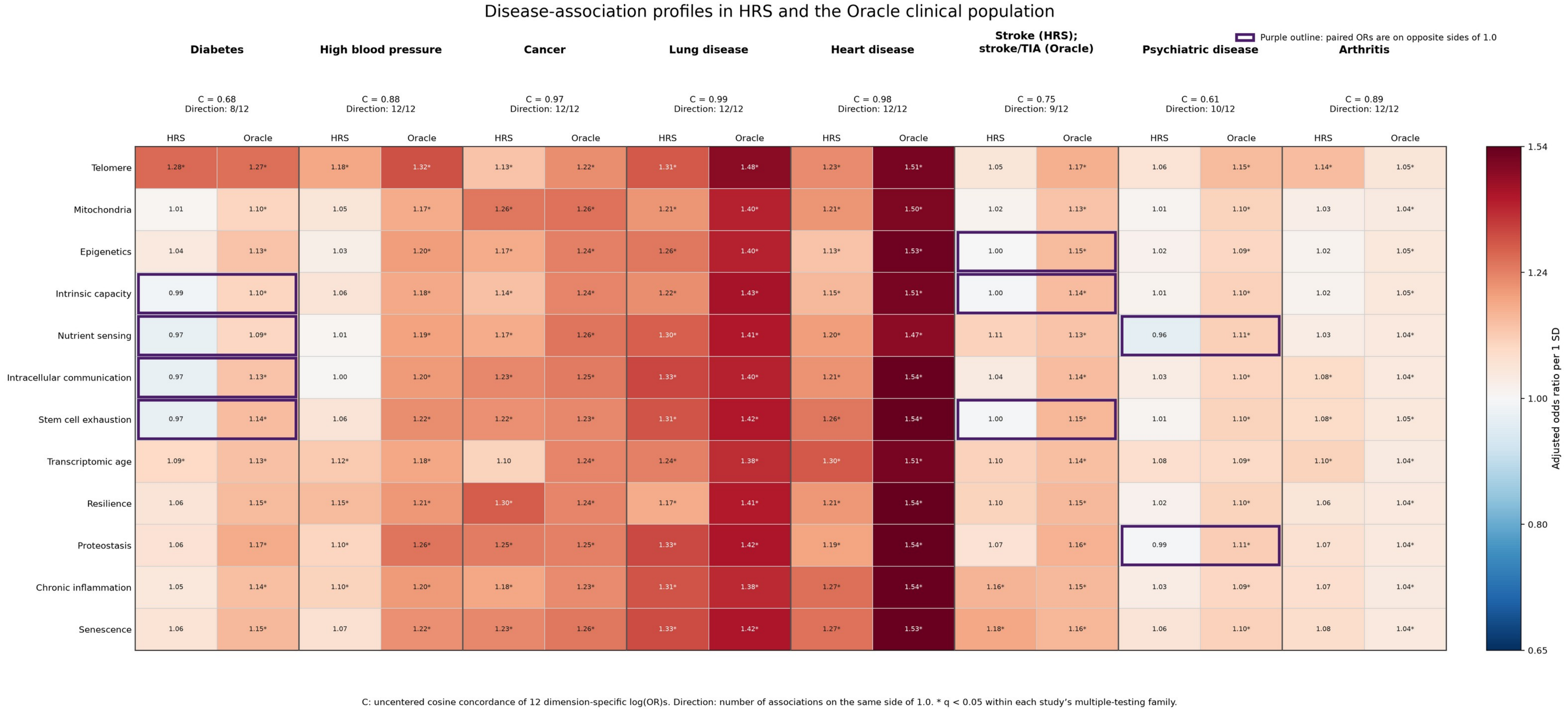



**Supplementary Figure S3.** Twelve shared pillars across eight disease pairs. Purple outlines mark opposite directions based on unrounded estimates. Stars use separate HRS 112-test descriptive and clinical 104-test primary BH families. The printed C statistic is uncentered cosine concordance of pillar log ORs, distinct from the Pearson correlation in main Figure 3b. HRS used RNA scores and self-reported conditions in 3,744 participants; clinical analyses used laboratory scores and coded diagnoses in 990,343. HRS stroke and clinical stroke/TIA definitions differ. All matched estimates are in Supplementary Data 5.

### Supplementary Figure S4. Clinical PhenoAge and fifteen disease chapters

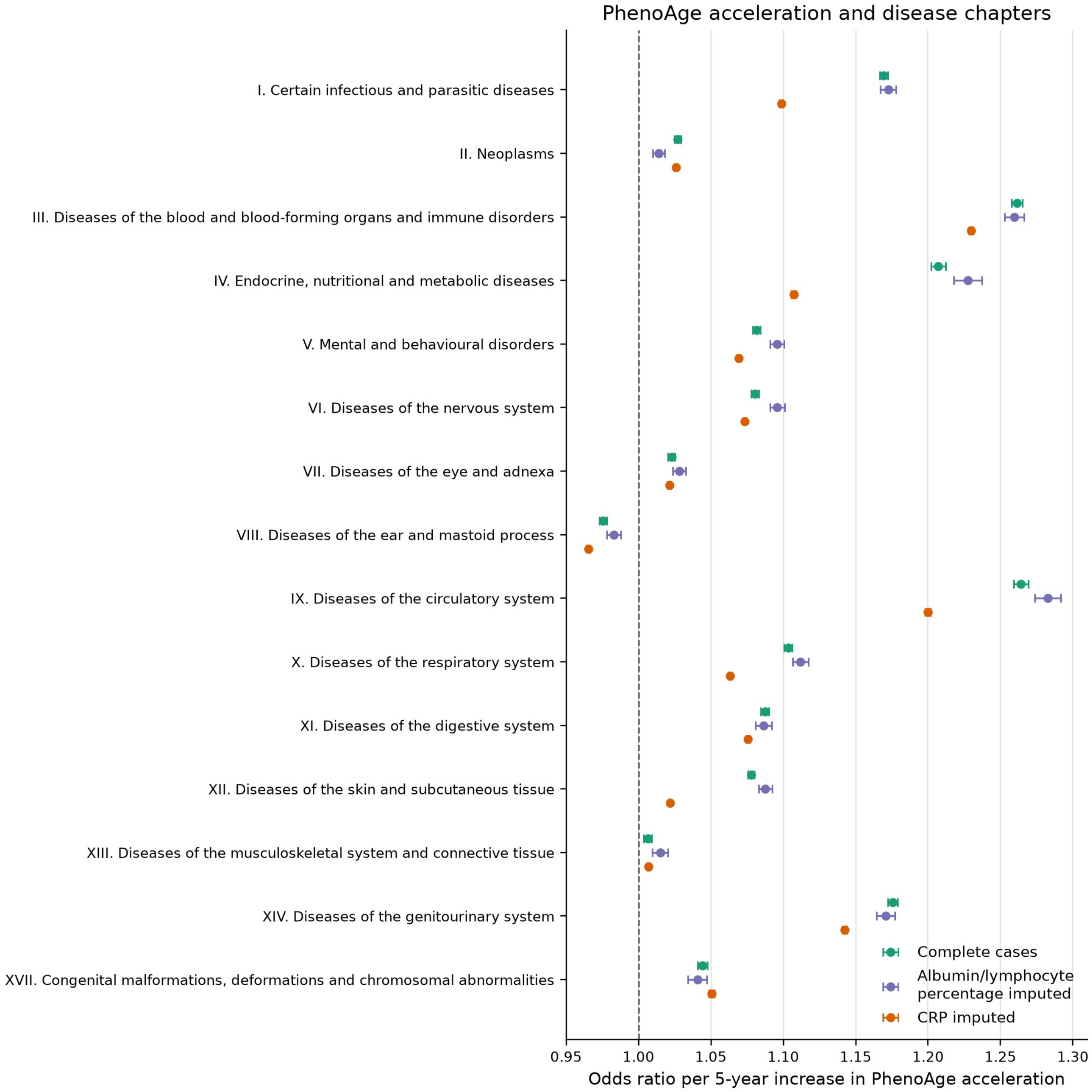



**Supplementary Figure S4.** ORs and 95% confidence intervals per five acceleration years in complete cases (morbidity N=330,696), participants with imputed albumin or lymphocyte percentage (N=105,600), and participants with imputed CRP (N=2,338,195). Models include population-specific acceleration slopes and adjust for age, age squared, recorded gender, observation years and population main effects. Chapter FDR families are separate by population and analysis. These cohorts differ from those used for Aging Hallmarks. Supplementary Table S4 reports associations with at least two chapters; full estimates appear in Supplementary Data 6.

### Supplementary Figure S5. Chapter associations in fixed order

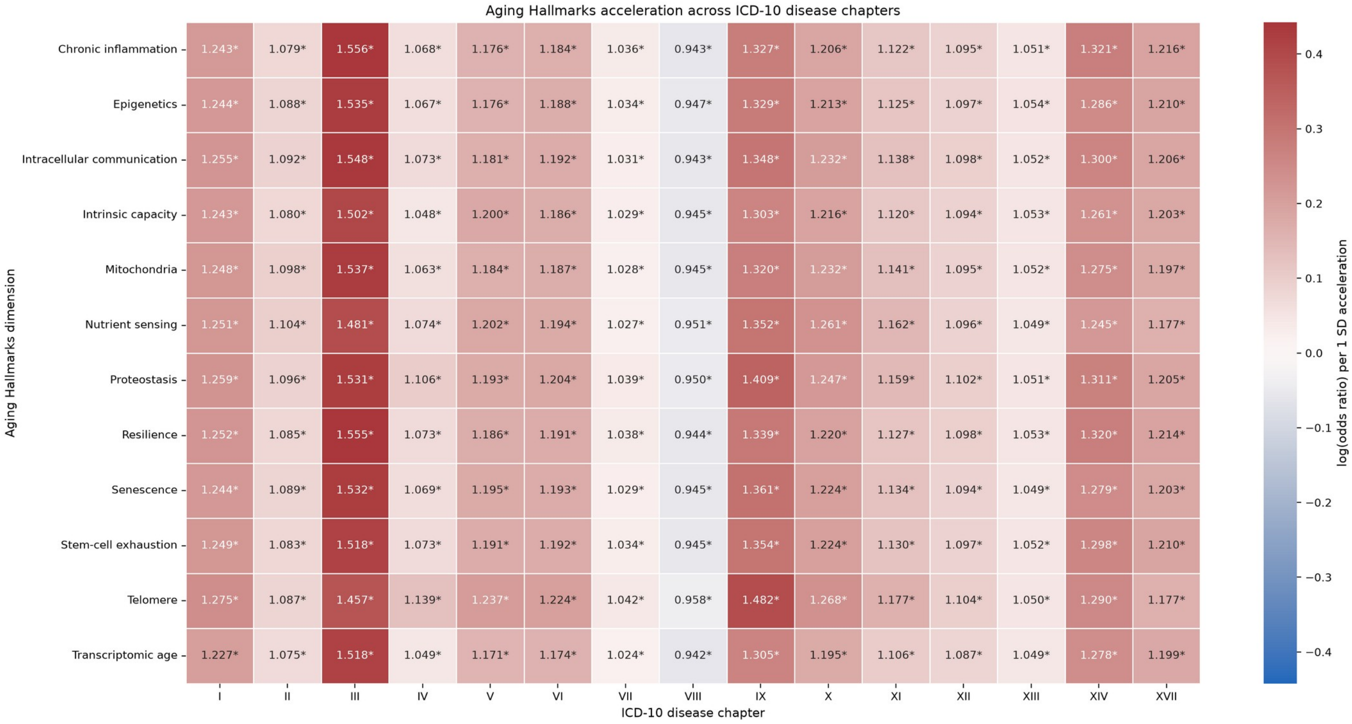


**Supplementary Figure S5.** The same 180 pillar–chapter associations as main Figure 4a, arranged in fixed order. ORs are per reference pillar SD in 1,017,523 participants, with age, age squared, prior observation and recorded gender adjustment. Stars use the primary 180-test BH family.

### Supplementary Figure S6. Chronological age and laboratory-predicted Aging Hallmarks scores

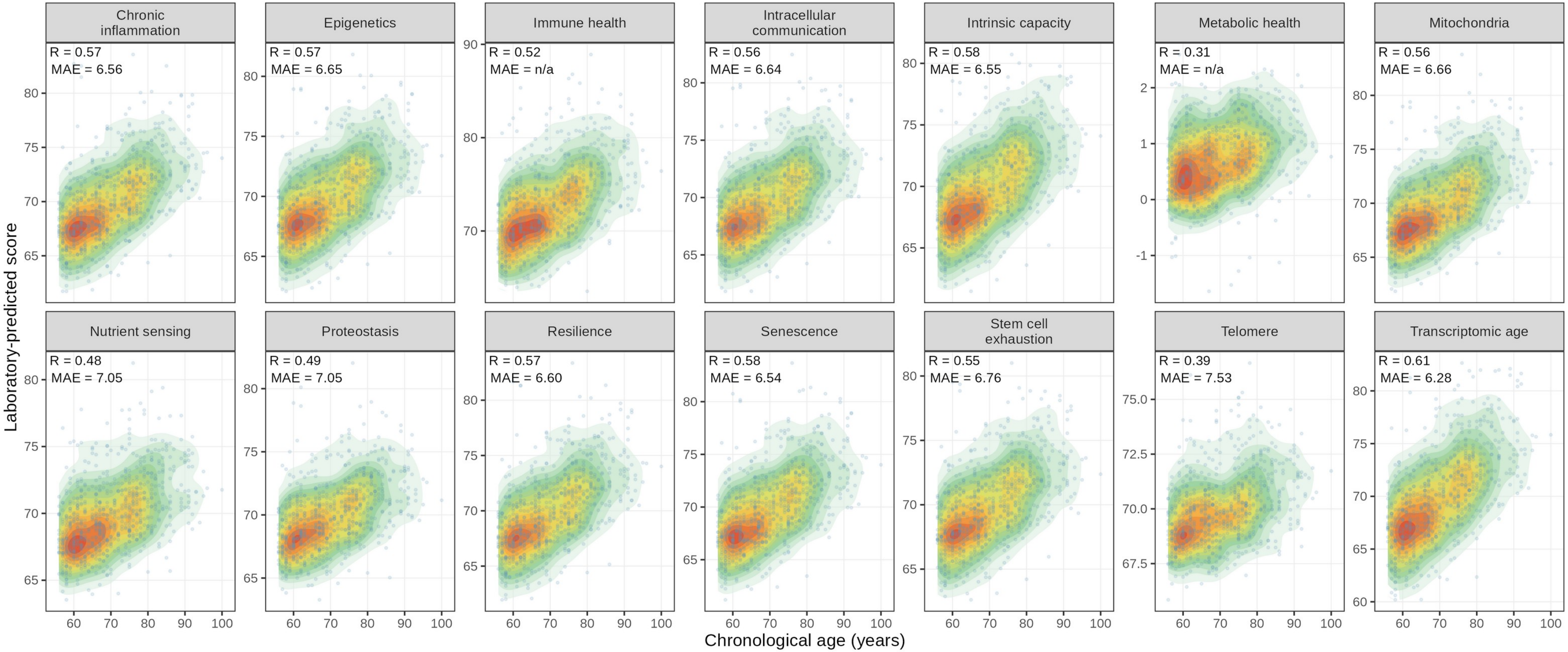


**Supplementary Figure S6.** Chronological age (horizontal axis) and laboratory-predicted Aging Hallmarks scores (vertical axis) in the same 778 held-out HRS participants evaluated in Figure 2a and c. Each facet shows one target; points represent participants and filled contours summarize their density. Annotations give Pearson R with chronological age and chronological-age MAE in years. MAE is marked n/a for immune health and metabolic health because these scores retain separate scales. Intrinsic-capacity and resilience scores retain their original age-model orientations, so higher values indicate older predicted age. The chronological-age axis is shared and score axes vary by target. Numerical results are provided in Supplementary Data 12b.

### Supplementary Figure S7. Chronological-age accuracy of original and expanded gene-set RNA models

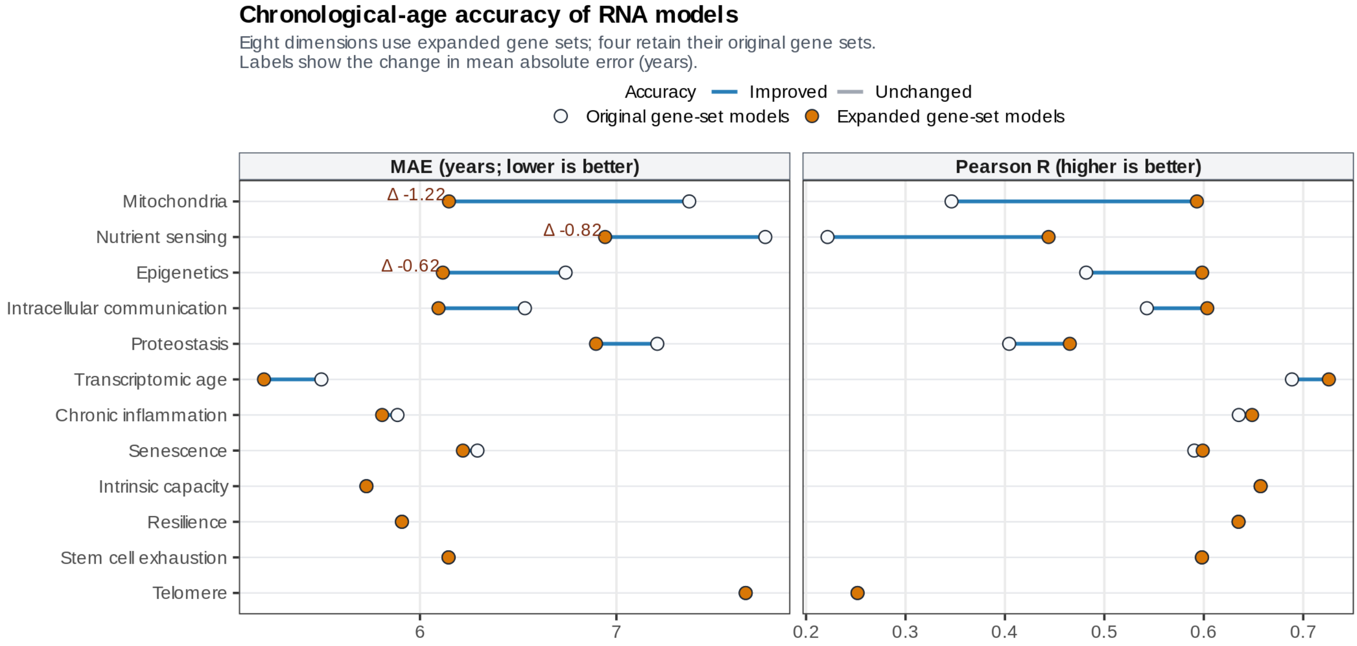


**Supplementary Figure S7.** Chronological-age mean absolute error (MAE, years) and Pearson R for twelve RNA age models in 782 held-out HRS participants. The expanded gene-set collection includes additional mapped transcriptomic-module genes in eight dimensions; four retain their original gene sets. Original gene-set comparators were refitted in HRS using the same participant splits and modeling procedure and differ from the previously developed RNA models. Δ denotes the expanded-model minus original-model MAE. Lower MAE and higher R indicate better chronological-age accuracy.

### Supplementary data

- Supplementary Data 1. Eight-disease primary associations
- Supplementary Data 2. Eight-disease diagnosis sensitivities
- Supplementary Data 3. Chapter pillar associations and sensitivities
- Supplementary Data 4. Chapter index associations and sensitivities
- Supplementary Data 5. Matched HRS and clinical associations
- Supplementary Data 6a. PhenoAge primary associations
- Supplementary Data 6b. PhenoAge sensitivity associations
- Supplementary Data 7. HRS prevalent-disease associations
- Supplementary Data 8a. Laboratory imputation accuracy
- Supplementary Data 8b. Score imputation accuracy
- Supplementary Data 8c. Imputation subgroup accuracy
- Supplementary Data 9. Laboratory-panel comparisons
- Supplementary Data 10a. Laboratory-model coefficients
- Supplementary Data 10b. Laboratory transformations
- Supplementary Data 10c. Laboratory standardization parameters
- Supplementary Data 11a. RNA gene-set definitions
- Supplementary Data 11b. RNA age-model gene mappings
- Supplementary Data 12a. Laboratory agreement with RNA-derived targets
- Supplementary Data 12b. Laboratory-score chronological-age diagnostic

The HRS association data report results for the expanded gene-set RNA models and the separately defined immune-health and metabolic-health scores. Laboratory-model specifications describe the final fourteen-measurement model containing white blood cell count. Association tables retain their specified multiplicity families and exposure units.

Supplementary Data 12 contains aggregate test-sample metrics for the fourteen-measurement panel containing WBC: Data 12a supplies the laboratory-to-RNA metrics for Figure 2a, and Data 12b supplies the chronological-age correlations for Figure 2c and the scatterplot annotations for Supplementary Figure S6. In Data 12b, chronological-age MAE and RMSE are undefined for the immune-health and metabolic-health targets and are left blank.

### Supplementary References


1. Wu F, Chebykin A, Rychkova A, et al. Simulated Microgravity Recapitulates Aspects of Biological Aging in Humans. *bioRxiv* [Preprint]. Version 1, posted March 5, 2026. doi:10.64898/2026.03.03.709404. Preprint.

2. Tyshkovskiy A, Kholdina D, Davitadze M, et al. Universal transcriptomic hallmarks of mammalian ageing and mortality. *Nature*. 2026;654:173–188. doi:10.1038/s41586-026-10542-3. Article.
